# Aboveground biomass and carbon stock dynamics in miombo woodlands of Tanzania

**DOI:** 10.64898/2026.12.01.770568

**Authors:** Dismas B. Mrwana, Ernest William Mauya, Charles J. Kilawe

## Abstract

Miombo woodlands are important carbon reservoirs, yet most biomass assessments in Tanzania rely on single inventories, providing limited evidence of carbon stock changes for measurement, reporting and verification (MRV). This study assessed changes in aboveground biomass, carbon stocks and the occurrence of direct drivers of forest degradation in the miombo woodlands of Liwale District between 2012 and 2025. Using a double-sampling-for-stratification design, 80 circular plots across 10 NAFORMA clusters were remeasured using procedures consistent with the baseline inventory. Tree diameters and heights were measured, and missing heights were estimated using selected height–diameter models. Basal area was calculated from tree diameters, stem volume and biomass were estimated using miombo-specific allometric equations, and aboveground carbon was derived from biomass. Paired *t*-tests were used to compare inventories, and descriptive statistics summarised visible signs of disturbance. The study revealed that mean basal area increased significantly from 10.96 to 12.58 m² ha⁻¹, while stand volume increased from 94.60 to 123.94 m³ ha⁻¹. Mean aboveground biomass increased significantly from 68.66 to 90.42 Mg ha⁻¹, and mean aboveground carbon stock increased from 34.33 to 45.21 Mg C ha⁻¹, equivalent to annual gains of 1.67 Mg ha⁻¹ yr⁻¹ and 0.84 Mg C ha⁻¹ yr⁻¹, respectively. The proportion of plots with visible disturbance declined from 70.9% to 41.9%, with agriculture and fire remaining the most frequently recorded drivers. In disturbed plots, mean biomass declined from 73.67 to 67.46 Mg ha⁻¹ and carbon stock declined from 36.84 to 33.73 Mg C ha⁻¹. In undisturbed plots, mean biomass increased from 84.72 to 101.13 Mg ha⁻¹ and carbon stock increased from 42.36 to 50.56 Mg C ha⁻¹. These findings indicate that Liwale contains both disturbed and relatively well-stocked undisturbed stands. The estimates provide a local reference for developing forest carbon baselines, supporting MRV and assessing carbon project feasibility in Liwale District.

## Introduction

The continued increase in greenhouse gas emissions has intensified global climate change, prompting the development of international mitigation mechanisms under the United Nations Framework Convention on Climate Change [1]. A substantial proportion of these emissions originates from land-use change, deforestation, and forest degradation, which together contribute approximately 13–21% of global greenhouse gas emissions [2,3]. In response, global climate policies such as Reducing Emissions from Deforestation and Forest Degradation, conservation, sustainable management of forests, and enhancement of forest carbon stocks (REDD+) were established to reduce emissions and enhance forest carbon sequestration [4,5]. Effective implementation of REDD+ depends on robust Measurement, Reporting, and Verification (MRV) systems, which require reliable and scientifically sound estimates of forest biomass and carbon stocks over time [6]. In Africa, land-use change contributes a substantial share of national greenhouse gas emissions, often accounting for 30–50% in Sub-Saharan countries. In Tanzania, the land-use and forestry sector contributes more than 60% of national greenhouse gas emissions.

Although considerable efforts have been made to establish baseline biomass and carbon stock estimates at global and national scales, uncertainties remain in quantifying carbon stock changes over time, particularly in tropical forests where spatial and temporal variability is high [7]. Many assessments focus on one time estimates rather than repeated measurements capable of capturing carbon gains and losses [8–10]. Aboveground biomass (AGB), and consequently AGC, is spatially and temporally variable, particularly in tropical ecosystems where similar drivers may produce different ecological responses depending on local environmental and management conditions. Carbon stocks are generally estimated by multiplying aboveground biomass by the carbon concentration of tree biomass [11,12].

Recent studies have improved understanding of biomass and carbon stocks in miombo woodlands through both field measurements and advanced remote sensing approaches. For example, lidar-based assessments indicate that aboveground carbon stocks in miombo ecosystems may be 1.5–2.2 times higher than previously estimated using conventional allometric methods [13]. Field-based studies in Tanzania have also demonstrated significant carbon storage across different ecosystem pools, highlighting the importance of these woodlands in regional carbon budgets [14]. These findings emphasize the need for improved biomass estimation methods and repeated measurements to accurately capture carbon stock dynamics in miombo ecosystems.

Accurate estimation of aboveground biomass and carbon stock changes is therefore a critical component of climate change mitigation, enabling the quantification of carbon sequestration in forests and supporting initiatives like REDD+ (Reducing Emissions from Deforestation and Forest Degradation). Forests, which hold about 80% of aboveground terrestrial carbon, act as significant sinks; accurately measuring changes in these stocks helps in tracking carbon sequestration and identifying areas to prevent from becoming carbon sources [15]. Carbon stock is the quantity of carbon at a given time and therefore does not provide information about trends, which is necessary for sequestration assessment [16]. However, accurate biomass estimates are essential for tracking changes in the carbon stock through repeated assessment of carbon stock [17], widely used for both vegetation [18] and soil [16] to estimate carbon sequestration.

Miombo woodlands cover more than 90% of Tanzania’s forested land [19]. Despite their ecological importance, these woodlands are increasingly threatened by both direct and indirect drivers of deforestation and forest degradation. Proximate drivers include agricultural expansion, charcoal production, fuelwood collection, logging, mining, infrastructure development, and livestock grazing, all of which directly reduce forest cover and biomass. Globally, agriculture accounts for about 80% of deforestation, while in Tanzania it contributes approximately 70% of forest loss [20]. Underlying drivers such as population growth, poverty, weak governance, and market demand for forest products further intensify forest degradation and associated greenhouse gas emissions [18]. These pressures can alter forest structure and may lead to biomass and carbon losses, although the magnitude and direction of change may vary according to local forest condition, disturbance history and management context [21], highlighting the need for periodic reassessment of aboveground biomass and carbon stocks to understand temporal trends and support effective climate mitigation and forest management strategies.

Many studies have estimated above-ground biomass (AGB) and carbon stocks in tropical forests to support climate change mitigation initiatives such as REDD+ and national greenhouse gas inventories. However, most assessments rely on single-time measurements that provide baseline carbon estimates but do not capture temporal changes needed to determine whether carbon stocks are increasing or declining. For example, in Tanzania Munishi et al. [22] assessed biomass and carbon storage in miombo woodlands of the Southern Highlands of Tanzania using DBH-based models but did not evaluate temporal dynamics. Similarly, Urio and Manina [23] estimated above-ground biomass and carbon stocks in Sawago Forest Reserve based on single-period field measurements without follow-up monitoring. Repeated measurements provide direct estimates of biomass accumulation, mortality, recruitment, and carbon sequestration that cannot be inferred reliably from single-inventory assessments. Although the National Forest Resources Monitoring and Assessment (NAFORMA) provided zonal-level biomass and carbon estimates [24,25], site-specific and repeated-measure assessments of carbon stock changes remain limited. In Liwale District, where miombo woodlands are extensive, the extent to which aboveground biomass and carbon stocks have changed over time remains insufficiently quantified. Repeated assessments are therefore needed to improve MRV systems, support REDD+ implementation, and provide evidence for sustainable forest management. Strengthening repeated-measurement carbon stock assessments is therefore critical for improving MRV systems, supporting REDD+ implementation, and enhancing evidence-based climate mitigation planning at sub-national levels [6,26].

Therefore, the current study aimed to assess changes in aboveground biomass, aboveground carbon stocks and direct drivers of forest degradation in the miombo woodlands of Liwale District, Tanzania, between 2012 and 2025. Specifically, the study aimed to (i) determine changes in stand basal area and volume, (ii) quantify changes in aboveground biomass and aboveground carbon stocks, and (iii) identify the direct drivers of forest degradation and compare their occurrence between 2012 and 2025.

## Materials and methods

### Study area

The study was conducted in eight villages in Liwale District, southeastern Tanzania, where NAFORMA sample plots were distributed (Fig 1). The area lies between 9°52′–9°58′ S and 38°19′–38°36′ E and has generally undulating terrain reaching approximately 410 m above sea level [27]. Annual rainfall ranges from 600 to 1,000 mm, while the main dry season occurs from July to October [26]. The vegetation is dominated by miombo woodlands, particularly species of *Brachystegia, Julbernardia* and *Isoberlinia* [28]. The soils are predominantly deep sandy clays that are generally leached and nutrient-poor [9,11,29].

**Fig 1.**
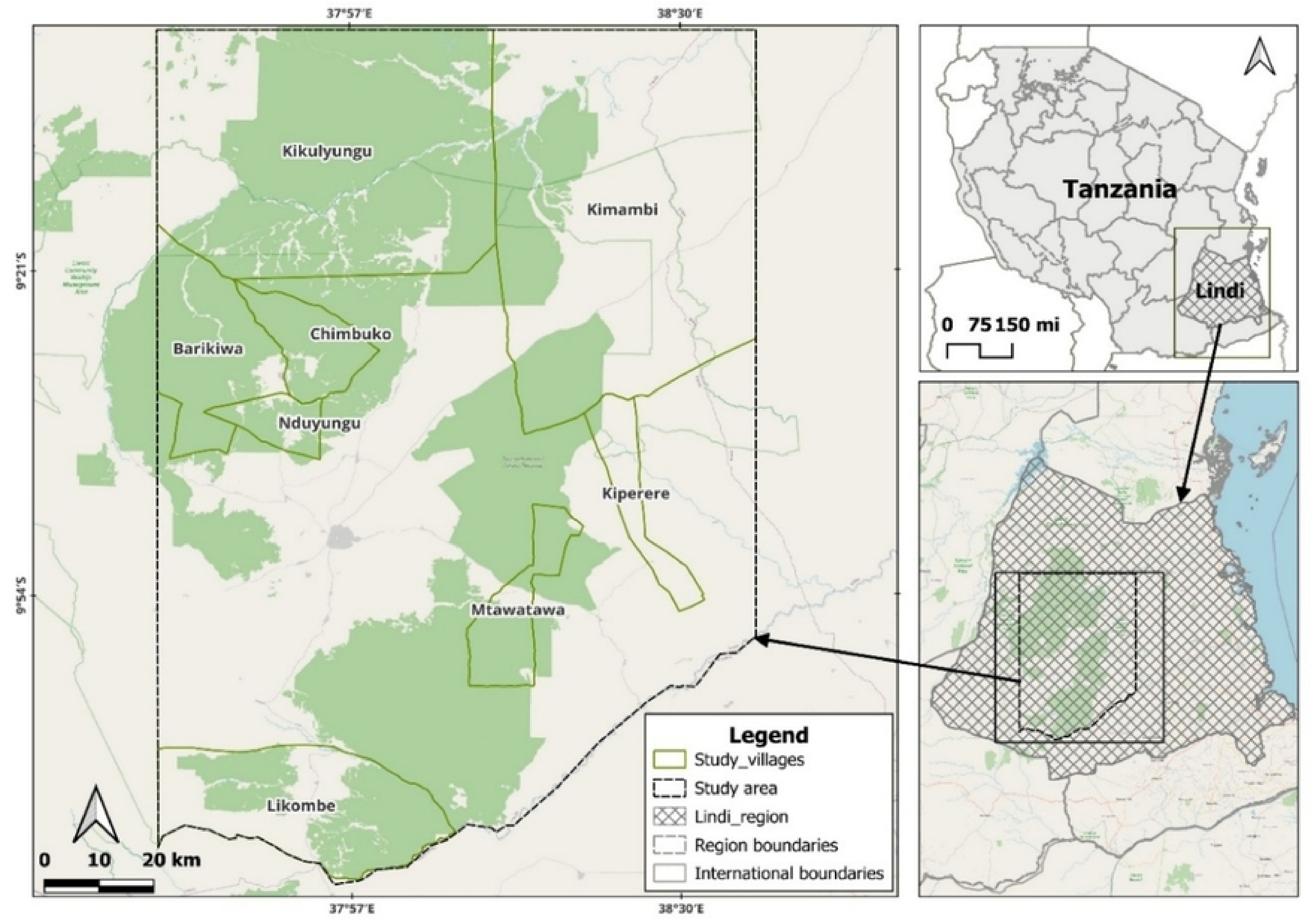
Map showing the location of the study area in Liwale District, Lindi Region, Tanzania, including the study villages and their geographical distribution within the district.

The sample plots were originally established during the 2011 NAFORMA national forest inventory [24]. A subset was remeasured in 2012 alongside airborne laser scanning data collection, and these measurements were used as the baseline because they provided the most complete and quality-controlled dataset [26]. The plots were remeasured again in 2025 using their original coordinates and NAFORMA field protocols. Within the eight villages, the plots occurred in Village Land Forest Reserves and general land, both of which were under village land. Forest resources in these areas are used for charcoal production, timber and pole harvesting, honey collection and hunting, while seasonal wildfires and other human activities also influence woodland conditions [30].

### Sampling design

The field plots used in this study were initially established by NAFORMA in 2011 [31]. NAFORMA [24] applied a double-sampling-for-stratification design developed through sampling simulations [32]. The first-phase sample comprised clusters of plots distributed on a 5 × 5 km grid across mainland Tanzania. These clusters, each containing 6–10 plots, were classified into 18 predefined strata based on predicted growing stock, expected measurement time and terrain slope [32]. Second-phase clusters were systematically selected from the first-phase sample using different sampling intensities based on optimal allocation and stratum-specific measurement costs [26]. Greater sampling intensity was allocated to strata with higher predicted growing stock, while lower intensity was allocated to those with lower growing stock. Only clusters selected during the second phase were measured in the field in 2011 [31]. The present study used 10 clusters, each comprising eight plots, resulting in 80 circular sample plots arranged in an L-shaped configuration (Fig 2). The plots within each cluster were spaced 250 m apart, while distances between clusters ranged from 5 to 45 km. The same plots were relocated and remeasured in 2025 using their original coordinates.

**Fig 2.**
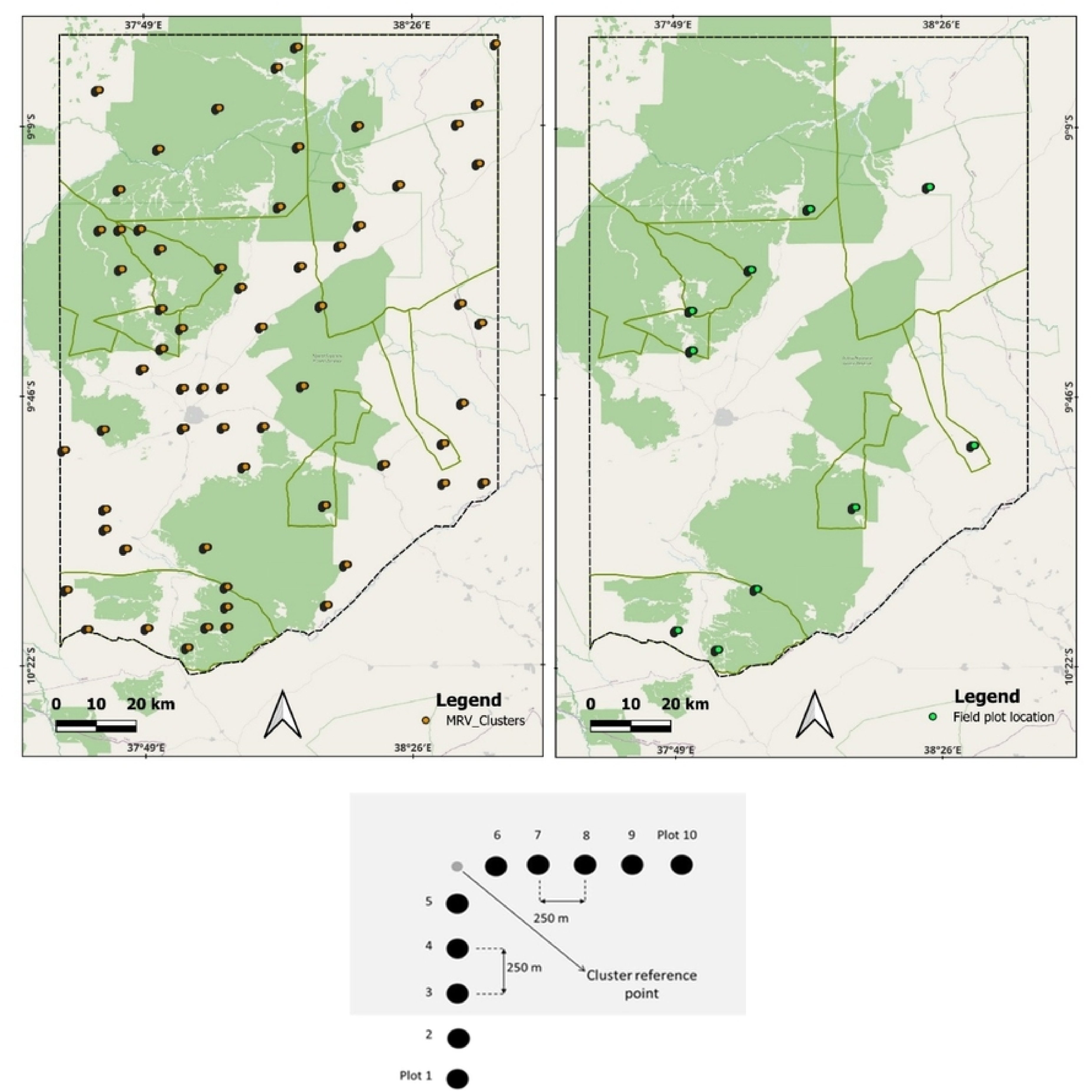
Distribution of all MRV clusters in the study area (left) and the ten clusters revisited during the 2025 field survey (right) in Liwale District, Tanzania and the standard layout of a NAFORMA cluster (bottom) [27].

### Data collection

Field measurements in 2025 followed the procedures used by NAFORMA in 2012. Each circular plot had a radius of 15 m. Data collection began at a fixed point on the northern side of the plot and proceeded clockwise. The three trees closest to the plot centre were identified and marked with paint for reference. Diameter at breast height (DBH) was measured at 1.3 m above ground using a caliper or diameter tape. The concentric subplots had radii of 1, 5, 10 and 15 m, with corresponding minimum DBH thresholds of 1, 5, 10 and 20 cm, respectively (Fig 3). The species of each measured tree was identified and recorded. The height of every fifth tree was measured using a Vertex hypsometer. Heights of the remaining trees were predicted using height–diameter models fitted to the measured trees. At each visited plot, field teams visually inspected the plot for signs of disturbance. They recorded the occurrence of each disturbance type based on the signs observed. When signs of more than one disturbance type were observed in the same plot, each type was recorded separately.

**Fig 3.**
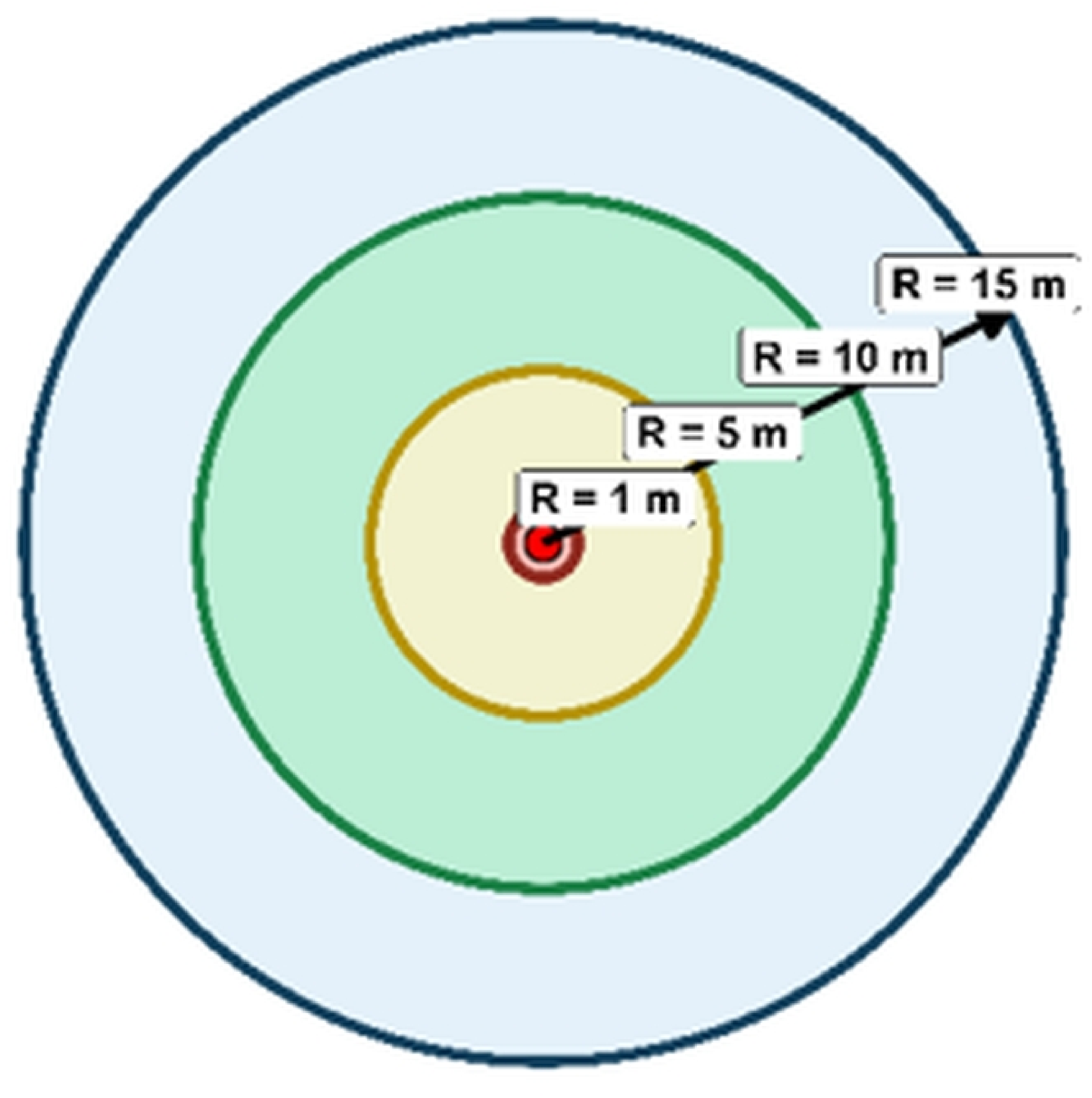
NAFORMA concentric sample plot design.

### Data analysis

Following data screening and quality control procedures, the number of usable observations was reduced from 1,500 to about 800 trees. The final dataset mainly consisted of trees with continuous and reliable measurements recorded across the inventory periods from 2012 to 2025. Trees with incomplete records, missing key variables, inconsistencies in remeasurement information, or unmatched identities between inventory periods were excluded from subsequent analyses.

### Height–diameter model testing

Tree height was measured for only a subset of trees during field inventories conducted in 2012, and 2025, whereas diameter at breast height (DBH) was measured for all trees. Therefore, height–diameter (H–DBH) models were tested to estimate missing tree heights from DBH measurements. Five nonlinear H–DBH model forms, namely Curtis (1), Michailoff (2), Näslund model 1 (3), Näslund model 2 (4), and Wykoff models (5) [33,34], were fitted separately for each inventory year using measured DBH and height data. The fitted model forms were:

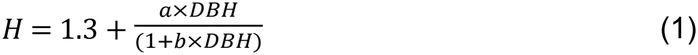

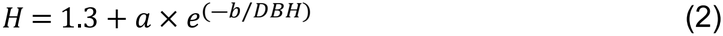

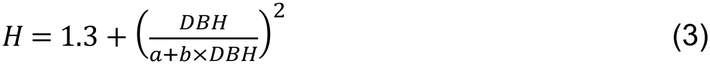

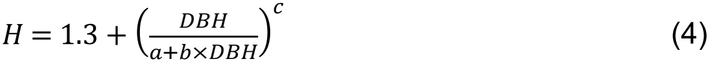

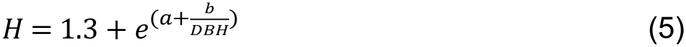

Where *H* is tree height (m), *DBH* is diameter at breast height (cm), and *a*, *b*, and *c* are model parameters estimated from the data. Model performance was evaluated using coefficient of determination (*R*^2^), root mean square error (RMSE), bias and Akaike Information Criterion (AIC). The best-performing model for each inventory year was selected and used to estimate heights for trees with missing height measurements.

### Estimation of stem volume, aboveground biomass and carbon stock

The estimated tree heights together with DBH measurements were subsequently used to estimate standing stem volume and aboveground biomass using generalized allometric equations developed for Miombo woodlands in Tanzania by Mauya et al. [35] and Mugasha et al. [36],respectively. Stem volume was estimated using the equation:

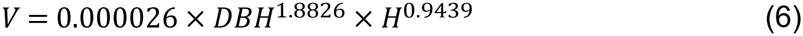

while aboveground biomass was estimated as:

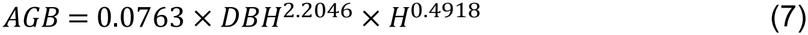

Where *V* is stem volume (*m*^3^), *AGB* is aboveground biomass (*kg*), *DBH* is diameter at breast height (*cm*), and *H* is tree height (*m*). The volume and aboveground biomass of all trees within each plot were summed to obtain plot-level estimates, which were subsequently converted to a per-hectare basis using the appropriate plot expansion factor.

Aboveground carbon (AGC) stock was estimated by applying a carbon conversion factor of 0.47 following IPCC [37]:

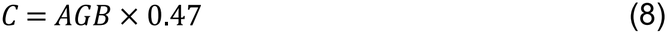

Biomass and carbon dynamics were quantified by calculating the difference between the 2025 remeasurement and the baseline inventories of 2012. Annual rates of biomass accumulation and carbon sequestration were determined by dividing the observed changes by the corresponding monitoring period of 13 years (2012–2025).

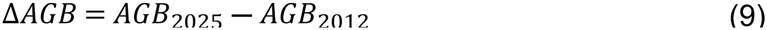

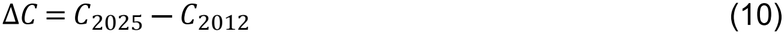

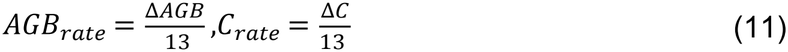

Basal area (*m*^2^ ℎ*a*^―1^) were also computed for each inventory year. Changes in stem volume, aboveground biomass, carbon stock and basal area between 2012 and 2025, were subsequently computed to assess carbon accumulation, and structural changes over time. A paired-samples *t*-test was used to determine whether mean basal area, stand volume, aboveground biomass and aboveground carbon stock differed significantly between 2012 and 2025. All analyses were conducted in R [38].

### Changes in drivers of forest degradation

Descriptive statistics were used to summarise the occurrence and frequency of each disturbance type recorded in the 2012 and 2025 inventories. For each inventory year, the frequency of each disturbance type was calculated as the number of plots in which its signs were observed and expressed as a percentage of all plots assessed that year. Disturbance types were ranked from most to least widespread based on these percentages. Changes in percentages and ranks between the two inventories were used to describe shifts in the occurrence of direct drivers of forest degradation.

## Results

### Height–diameter model selection

Five nonlinear height–diameter models were evaluated separately for the 2012 and 2025 inventories (Table 1). For the 2012 inventory, the Curtis model was selected with an AIC of 1085.83, RMSE of 3.25 m, MAE of 2.47 m, bias of 0.11 m, and pseudo-R² of 0.53. Although the Näslund model produced slightly lower RMSE and higher pseudo-R², the Curtis model had the lowest AIC and provided biologically realistic predictions across the observed diameter range; therefore, it was selected. For the 2025 inventory, the Wykoff model was selected with an AIC of 1090.29, RMSE of 3.91 m, MAE of 2.68 m, bias of 0.06 m, and pseudo-R² of 0.49. The corresponding parameter estimates for the selected models are presented in Table 2. Residual diagnostics showed that residuals for both selected models were generally centred around zero, with no pronounced systematic trends across the range of predicted tree heights. The residual distributions were approximately symmetric and concentrated around zero, although greater variability was observed for larger predicted heights and diameters (Fig 4).

**Fig 4.**
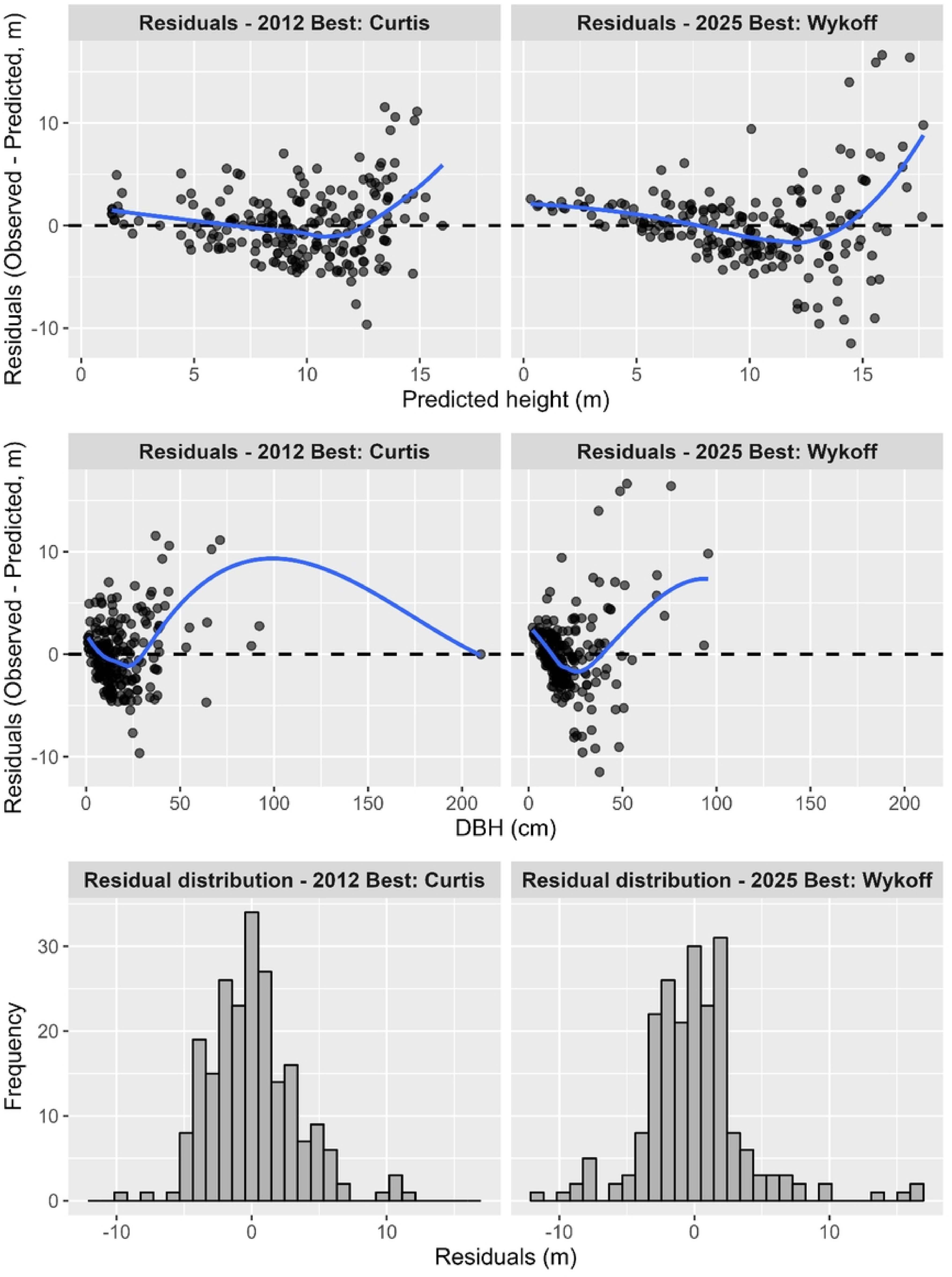
Residual diagnostics of the selected height–diameter models for the 2012 (Curtis) and 2025 (Wykoff) inventories.

**Table 1.** Performance statistics of candidate height–diameter models evaluated for the 2012 and 2025 inventories.

| **Year** | **Model** | **AIC** | **RMSE (m)** | **MAE (m)** | **Bias (m)** | **Pseudo-R<sup>2</sup>** |
|---|---|---|---|---|---|---|
| **2012** | Naslund I | 1096.68 | 3.13 | 2.41 | 0.03 | 0.56 |
|  | **Curtis** | **1085.83** | **3.25** | **2.47** | **0.11** | **0.53** |
|  | Naslund II | 1096.68 | 3.13 | 2.41 | 0.03 | 0.56 |
|  | Michailoff | 1088.65 | 3.27 | 2.49 | 0.12 | 0.52 |
|  | Wykoff | 1088.24 | 3.26 | 2.51 | 0.17 | 0.52 |
| **2025** | Naslund I | 1096 | 3.68 | 2.52 | 0.05 | 0.55 |
|  | Curtis | 1094.8 | 3.92 | 2.63 | −0.06 | 0.49 |
|  | Naslund II | 1096 | 3.68 | 2.52 | 0.05 | 0.55 |
|  | Michailoff | 1097.39 | 3.94 | 2.66 | −0.05 | 0.49 |
|  | **Wykoff** | **1090.29** | **3.91** | **2.68** | **0.06** | **0.49** |

Bold type indicates the model selected for each inventory year. AIC, Akaike Information Criterion; RMSE, root mean square error; MAE, mean absolute error.

**Table 2.** Parameters and performance statistics of the selected height–diameter models used for height prediction.

| **Year** | **Selected H–DBH model** | **a** | **b** | **RMSE (m)** | **Bias (m)** | **Pseudo-R²** |
|---|---|---|---|---|---|---|
| 2012 | Curtis | 15.328 | 8.7188 | 3.25 | 0.11 | 0.53 |
| 2025 | Wykoff | 3.0078 | −12.9699 | 3.91 | 0.06 | 0.49 |

### Forest structure change

#### Basal area and volume changes between 2012 and 2025

Mean tree diameter increased from 18.83 ± 0.53 cm in 2012 to 22.78 ± 0.57 cm in 2025, representing an increase of 3.95 cm (21.0%) over the 13-year period and an annual increase of 0.30 cm per year (Table 3). Mean tree height increased from 9.61 ± 0.12 m to 10.28 ± 0.14 m, equivalent to an increase of 0.67 m (7.0%) and an annual increase of 0.05 meter per year. The observed diameter ranges were 1.1– 210.0 cm in 2012 and 1.9–235.7 cm in 2025, whereas tree heights ranged from 1.5 to 26.0 m and from 2.5 to 33.5 m, respectively. At the stand level, mean basal area increased from 12.50±1.08 to 14.30±1.26m² ha⁻¹, corresponding to a net gain of 1.80 m² ha⁻¹ (14.4%) and an average annual increase of 0.14 m² ha⁻¹ year⁻¹ (*t*_74_ = 4.37, *p* < 0.001). Mean stand volume increased from approximately 95.00± 11.84 m³ ha⁻¹ in 2012 to 124.00± 16.45 m³ ha⁻¹ in 2025. This represented a net gain of 29.00 m³ ha⁻¹ (30.5%) and an average annual accumulation of 2.23 m³ ha⁻¹ year⁻¹. (*t*_74_ = 5.63, *p* < 0.001; Fig 5).

**Fig 5.**
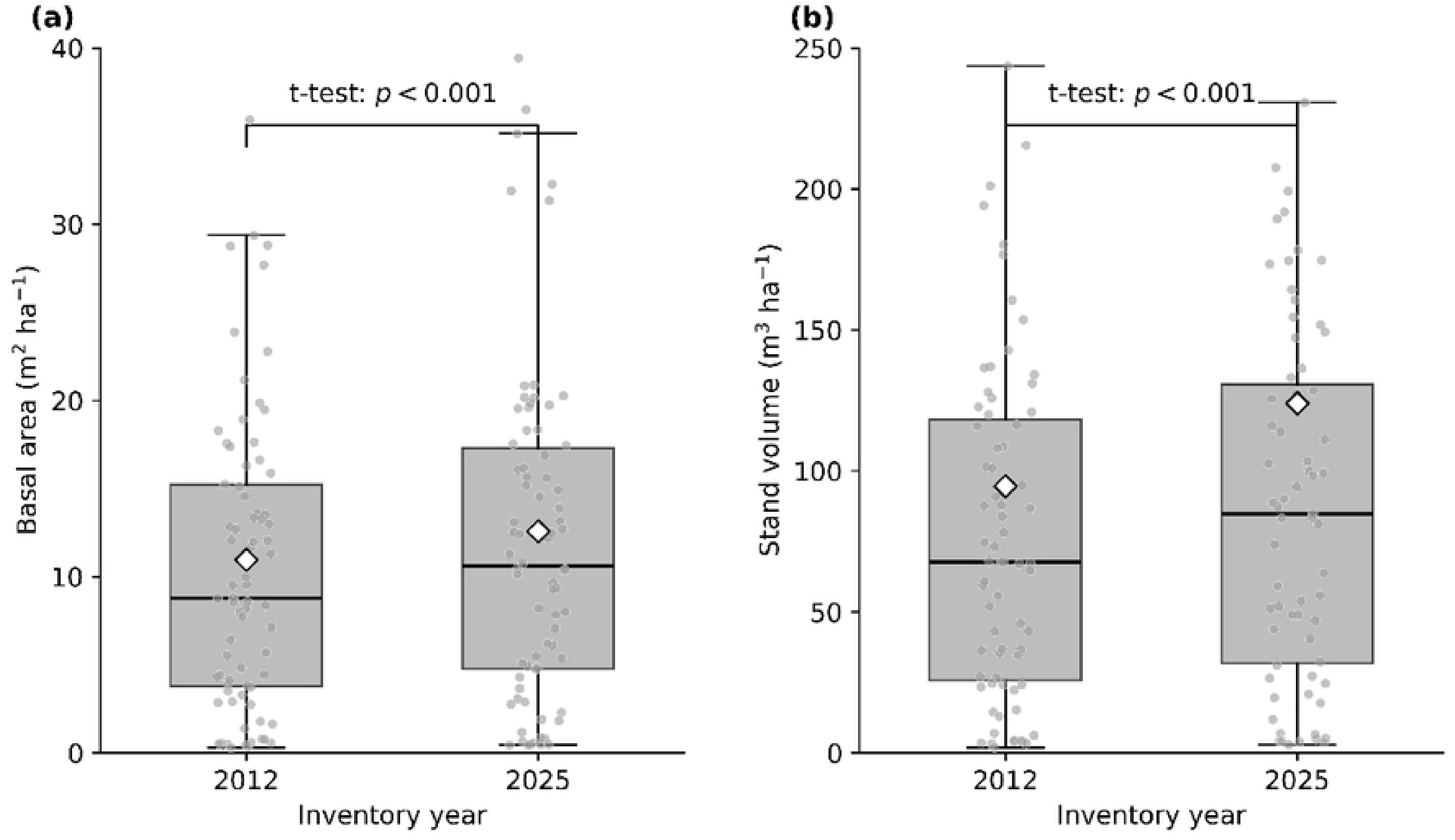
Comparison of basal area (a) and stand volume (b) between the 2012 and 2025 inventories.

**Table 3.** Changes in stand structural attributes between 2012 and 2025.

| **Structural attribute** | **2012** | **2025** | **Net change** | **Change (%)** | **Annual change** |
|---|---|---|---|---|---|
| Mean DBH (cm) | 18.83 ± 0.53 | 22.78 ± 0.57 | +3.95 | +21 | +0.30 cm year<sup>-1</sup> |
| Mean tree height (m) | 9.61 ± 0.12 | 10.28 ± 0.14 | +0.67 | +7 | +0.05 m year<sup>-1</sup> |
| Basal area (m<sup>2</sup> ha<sup>-1</sup>) | 12.5± 1.08 | 14.3± 1.26 | +1.8 | +14.4 | +0.14 m<sup>2</sup> ha<sup>-1</sup> year<sup>-1</sup> |
| Volume (m<sup>3</sup> ha<sup>-1</sup>) | 95± 11.84 | 124± 16.45 | +29 | +30.5 | +2.23 m<sup>3</sup> ha<sup>-1</sup> year<sup>-1</sup> |

#### Aboveground biomass and carbon stock dynamics between 2012 and 2025

Mean aboveground biomass increased from 68.66 ± 9.16 Mg ha⁻¹ in 2012 to 90.42 ± 12.69 Mg ha⁻¹ in 2025. This represented a net gain of 21.77 Mg ha⁻¹ over the 13-year period and an average annual accumulation rate of 1.67 Mg ha⁻¹ year⁻¹. Similarly, mean aboveground carbon stock increased from 34.33 ± 4.58 Mg C ha⁻¹ to 45.21 ± 6.35 Mg C ha⁻¹, corresponding to a net gain of 10.88 Mg C ha⁻¹ and an average annual accumulation rate of 0.84 Mg C ha⁻¹ year⁻¹ (Table 4). The study revealed significant differences in aboveground biomass and carbon stocks between 2012 and 2025, with both parameters being significantly higher in 2025 than in 2012 (*t*_74_ = 5.55, *p* < 0.001; Fig 6).

**Fig 6.**
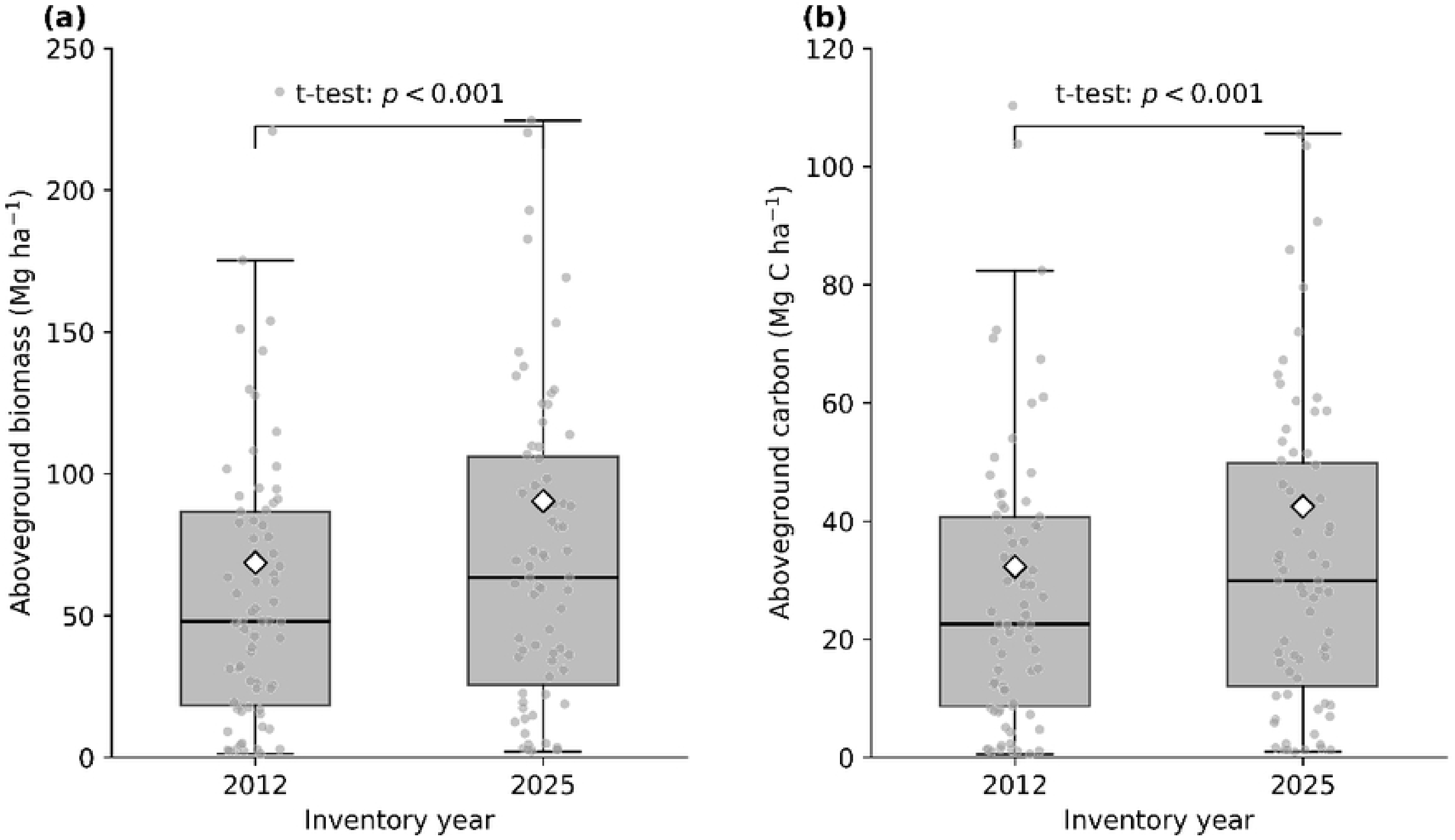
Comparison of aboveground biomass (a) and carbon stocks (b) between the 2012 and 2025 inventories.

**Table 4.** Aboveground biomass and carbon stocks, net changes and annual accumulation rates between 2012 and 2025.

| **Parameter** | **2012** | **2025** | **Change** | **Annual change** |
|---|---|---|---|---|
| Aboveground biomass | 68.66 ± 9.16 Mg ha<sup>-1</sup> | 90.42 ± 12.69 Mg ha<sup>-1</sup> | +21.77 Mg ha<sup>-1</sup> | +1.67 Mg ha<sup>-1</sup> year<sup>-1</sup> |
| Aboveground carbon | 34.33 ± 4.58 Mg C ha<sup>-1</sup> | 45.21 ± 6.35 Mg C ha<sup>-1</sup> | +10.88 Mg C ha<sup>-1</sup> | +0.84 Mg C ha<sup>-1</sup> year<sup>-1</sup> |

#### Changes in drivers of forest degradation from 2012 to 2025

The proportion of plots with visible signs of disturbance declined from 70.9% in 2012 to 41.9% in 2025, a decrease of 29% (Fig 7). Agriculture was the most frequently recorded disturbance in both inventories, accounting for 46.3% of all disturbance records in 2012 and 37.5% in 2025. Fire ranked second, accounting for 24.2% of records in 2012 and 29.2% in 2025, followed by grazing (21.1% and 22.9%, respectively). Settlement and illegal logging were the least frequently recorded disturbances in both inventories, each accounting for less than 7% of disturbance records in either year.

**Fig 7.**
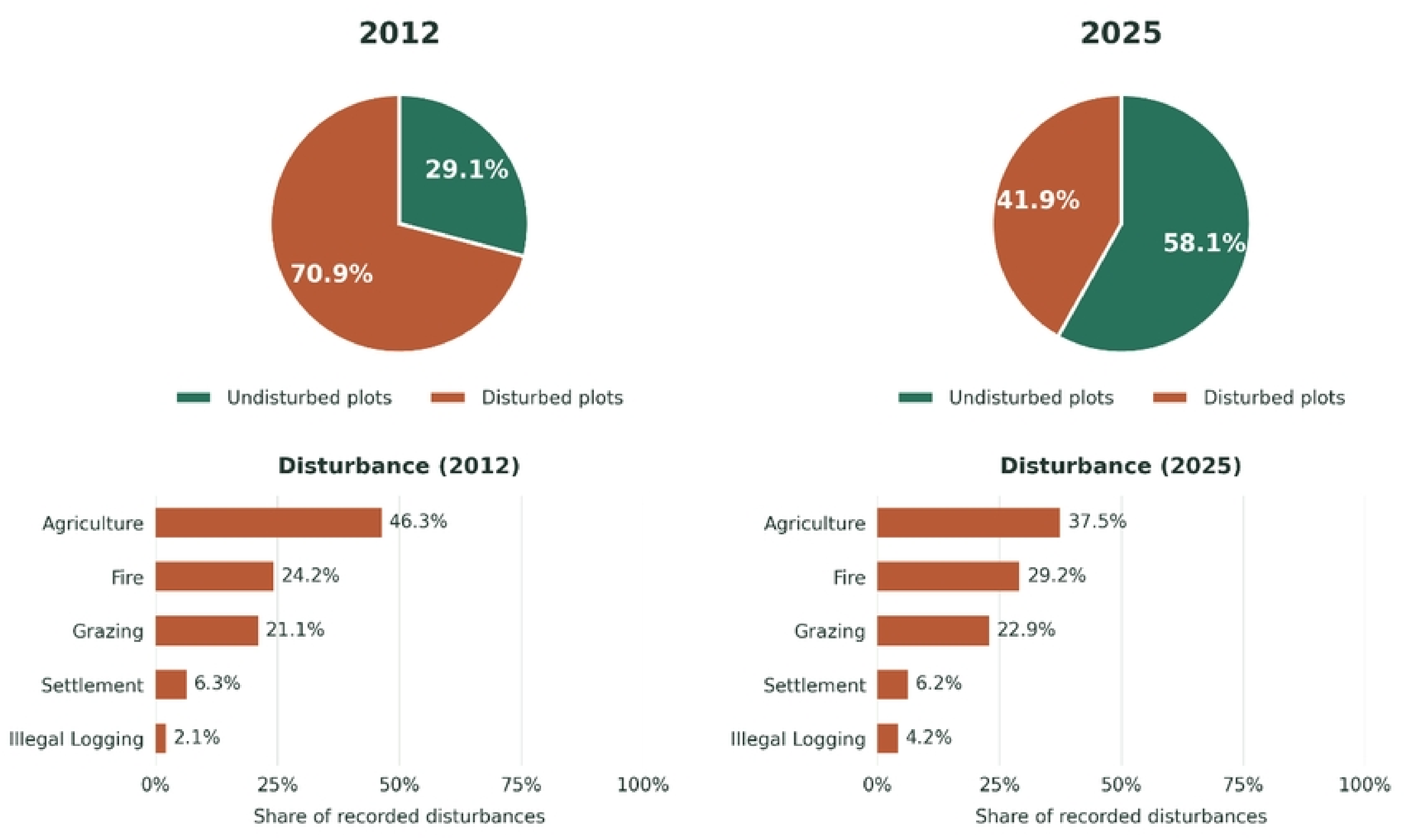
Drivers of forest degradation recorded in permanent sample plots in the miombo woodlands of Liwale District, Tanzania, in 2012 and 2025.

The study revealed that mean aboveground biomass and carbon stocks were lower in disturbed plots than in undisturbed plots in both 2012 and 2025 (Table 5). Over this period, mean biomass in disturbed plots declined from 73.67 ± 25.46 to 67.46 ± 32.30 Mg ha⁻¹, while mean carbon stock declined from 36.84 ± 12.73 to 33.73 ± 16.15 Mg C ha⁻¹. In undisturbed plots, mean biomass increased from 84.72 ± 7.29 to 101.13 ± 8.79 Mg ha⁻¹, and mean carbon stock increased from 42.36 ± 3.65 to 50.56 ± 4.39 Mg C ha⁻¹.

**Table 5.** Mean aboveground biomass and carbon stocks (± SE) in disturbed and undisturbed plots in the miombo woodlands of Liwale District, Tanzania, in 2012 and 2025.

| **Status** | **Year** | **Plots (n)** | **AGB (Mg ha<sup>−1</sup>)** | **AGC (Mg C ha<sup>−1</sup>)** |
|---|---|---|---|---|
| Undisturbed | 2012 | 60 | 84.72 ± 7.29 | 42.36 ± 3.65 |
|  | 2025 | 56 | 101.13 ± 8.79 | 50.56 ± 4.39 |
| Disturbed | 2012 | 20 | 73.67 ± 25.46 | 36.84 ± 12.73 |
|  | 2025 | 24 | 67.46 ± 32.30 | 33.73 ± 16.15 |

AGB, aboveground biomass; AGC, aboveground carbon; SE, standard error.

## Discussion

### Height–diameter model selection, basal area and volume change

The Curtis and Wykoff models provided the most suitable height predictions for the 2012 and 2025 inventories, respectively. Residuals were centred near zero across most of the prediction range, supporting the use of the selected models to estimate missing tree heights. Mugasha et al. [39] similarly used residual plots to evaluate height–diameter models for Tanzanian forests. The difference in model selection is consistent with previous evidence that height–diameter relationships vary across forest types and stand conditions in Tanzania. Mugasha et al. [39] identified basal area as the most influential stand variable among those tested. The increase in basal area in Liwale provides ecological context for the different height–diameter relationships fitted to the two inventories. Basal area increased from approximately 12.5 to 14.3 m² ha⁻¹, while stand volume increased from approximately 95 to 124 m³ ha⁻¹. Together with increases in mean tree diameter and height, these changes indicate continued stand development and accumulation of woody material. The estimated volume increment in Liwale of about 2.2 m³ ha⁻¹ yr⁻¹ was close to the 2.3 m³ ha⁻¹ yr⁻¹ reported by Malimbwi et al. [40] for miombo regrowth at Kitulangalo, Tanzania. In Mozambique, Williams et al. [41] similarly found that basal area and stem biomass increased with time since cultivation ceased. These observations show that increases in tree size can translate into appreciable gains in stand volume and woody biomass over decadal periods. Comparable changes in stand structure have been documented elsewhere in Tanzanian miombo. In Morogoro, Swalehe et al. [42] found that basal area, stand volume and aboveground biomass were higher in stands six years after selective charcoal harvesting than in stands one year after harvesting. At Kitulangalo Forest Reserve, Njoghomi et al. [43] recorded an increase in the number of main stems over nine years, even as total stem density declined. These findings illustrate how woodland development can involve both accumulation of woody material and changes in how it is distributed among stems.

### Aboveground biomass and carbon stock dynamics

Mean aboveground biomass increased significantly from 68.66 to 90.42 Mg ha⁻¹ between 2012 and 2025, an increase of approximately 32% and an average net gain of 1.67 Mg ha⁻¹ yr⁻¹. The concurrent increases in basal area and volume indicate that the biomass gain accompanied the accumulation of woody material in the sampled stands. This relationship has an allometric basis because tree diameter and height are predictors of stem volume and aboveground biomass in Tanzanian miombo [35,36]. A similar increase was recorded by Ribeiro et al. [44] in Niassa National Reserve, Mozambique, where woody biomass rose by 3 Mg ha⁻¹ over four years, equivalent to approximately 0.75 Mg ha⁻¹ yr⁻¹. The annual gain in Liwale was higher than that reported for Niassa. These studies show a common pattern of woody biomass accumulation across miombo woodlands, with the rate varying among sites.

Aboveground carbon stocks increased from approximately 32.27 to 42.50 Mg C ha⁻¹, equivalent to a net gain of 10.23 Mg C ha⁻¹ and an average annual gain of 0.79 Mg C ha⁻¹ yr⁻¹. This rate is close to the 0.83 ± 0.10 Mg C ha⁻¹ yr⁻¹ reported by McNicol et al. [45] for tree carbon accumulation following cultivation in southeastern Tanzania and the 0.70 Mg C ha⁻¹ yr⁻¹ reported by Williams et al. [41] for regrowing miombo in Mozambique. The agreement with these regional estimates shows that the carbon gain in Liwale was comparable in magnitude to those observed in other miombo woodlands undergoing regrowth.

The aboveground carbon stocks recorded in Liwale also illustrate the variation in carbon storage among miombo woodlands. The 2025 estimate of 42.50 Mg C ha⁻¹ exceeded the 24.71 Mg C ha⁻¹ reported for aboveground trees in Tanzanian dry miombo by Mwakalukwa et al. [14] and the mean field estimate of 28 Mg C ha⁻¹ reported by Macave et al. [46] in Niassa Special Reserve, northern Mozambique. Handavu et al. [47] reported a higher aboveground tree carbon stock of 125.3 Mg C ha⁻¹ in Zambia’s Copperbelt miombo. These estimates place Liwale within the broad regional variation in miombo carbon stocks documented by Gumbo et al. [48] and Bulusu et al. [49]. Within Tanzania, Lusambo et al. [8] also reported biomass gains in miombo woodlands under participatory forest management, while Kashindye et al. [50] examined temporal changes in forest cover, stocking and aboveground tree biomass. Earlier work in Liwale used field inventories to estimate living biomass and carbon stocks at the landscape scale [51], and Ene et al. [52] combined national forest inventory data with airborne laser scanning to estimate aboveground biomass change in miombo woodlands. The 13-year remeasurement in Liwale complements these studies by documenting the magnitude and direction of aboveground carbon change in repeated NAFORMA sample plots.

### Changes in drivers of forest degradation from 2012 to 2025

The proportion of sampled plots with visible signs of disturbance declined from 70.9% in 2012 to 41.9% in 2025. Agriculture remained the most frequently recorded disturbance, accounting for 46.3% of disturbance records in 2012 and 37.5% in 2025. Fire ranked second in both inventories and accounted for a larger share of records in 2025 (29.2%) than in 2012 (24.2%). The persistence of agriculture and fire as the two leading disturbances in Liwale is consistent with Doggart et al. [20], who recorded crop cultivation in 89% and signs of fire in 77% of sampled deforested plots across Tanzania. Fire is particularly relevant to biomass dynamics in miombo woodlands because intense burns can kill aboveground stems, including larger trees, as Ryan et al. [9] documented experimentally in Mozambique.

The prominence of agriculture in Liwale also fits the broader pattern of land-use pressure reported in mainland Tanzania. Nzunda and Midtgaard [53] found higher deforestation in unprotected areas and in areas closer to roads, railways and towns, as well as in areas with higher population density and regional gross domestic product. Within agricultural landscapes, the cessation of cultivation can also allow woody vegetation to recover. In Mozambican miombo, Montfort et al. [29] documented structural and floristic recovery on former cultivation sites. Yirdaw et al. [54] observed a similar pattern in Laos, where woody species richness in fallow regrowth approached that of old-growth forest while stand structure and species composition remained distinct. Recovery after disturbance has also been documented in Zambian miombo. Syampungani et al. [55] described woody species development in stands regenerating after charcoal production and slash-and-burn cultivation, while Syampungani et al. [56] documented coppicing among species harvested for charcoal. These studies illustrate how surviving root systems and stumps can support stem regeneration after disturbance. Furthermore, Manyanda et al. [25] quantified aboveground carbon removals associated with different disturbance drivers in Tanzania, demonstrating the contribution of human-induced disturbances to biomass and carbon losses in miombo landscapes.

In Liwale, the decline in the proportion of plots with visible disturbance signs coincided with increases in basal area, stand volume, aboveground biomass and carbon stocks. This pattern is consistent with continued woodland development across the sampled plots. The persistence of agriculture and fire alongside those gains shows that carbon accumulation and local disturbance occurred within the same woodland landscape. In Mozambique, Williams et al. [41] documented woody carbon accumulation after cultivation ceased, further illustrating the contribution of recovering stands to woodland carbon gains.

Recording carbon gains alongside visible disturbances demonstrates the value of repeated field inventories for forest monitoring. Solberg et al. [6] demonstrated an approach for monitoring forest carbon in Tanzanian woodland, while Skole et al. [57] showed how degradation can be incorporated into national forest monitoring for REDD+ in Malawi. In Tanzania, Dokken et al. [58] identified land and forest tenure as important considerations for REDD+ implementation. The Liwale inventories contribute field evidence on both the direction of aboveground carbon change and the disturbances that remain evident within the sampled woodland as the study revealed that mean aboveground biomass (AGB) in undisturbed plots ranged from 84.72 to 101.13 Mg ha⁻¹, while mean aboveground carbon stock (AGC) ranged from 42.36 to 50.56 Mg C ha⁻¹. These values were comparable to those reported by Mwakalukwa and Andrew [59], who found an AGB of 95.86 Mg ha⁻¹ and an AGC of 46.97 Mg C ha⁻¹ for trees and shrubs in the wet miombo woodlands of Litwang’ata Village Land Forest Reserve, Tanzania. In disturbed plots, mean AGB declined from 73.67 to 67.46 Mg ha⁻¹, and mean AGC declined from 36.84 to 33.73 Mg C ha⁻¹.

Despite this decline, AGC remained above the 24.71 Mg C ha⁻¹ reported by Mwakalukwa et al. [14] for aboveground trees in dry miombo in Iringa, Tanzania, and the 21.2 Mg C ha⁻¹ reported by Ryan et al. [9] for aboveground tree biomass in the dry miombo woodlands of Nhambita, Mozambique. These findings indicate that Liwale contains both disturbed and relatively well-stocked undisturbed stands.

## Conclusions

The study concluded that basal area, stand volume, aboveground biomass and aboveground carbon stocks increased overall in the assessed miombo woodlands of Liwale District between 2012 and 2025. These gains coincided with a decline in the proportion of repeated NAFORMA sample plots showing visible signs of disturbance. The findings indicate that Liwale contains both disturbed and relatively well-stocked undisturbed stands. Plots with no observed disturbance had higher mean aboveground biomass and carbon stocks in both inventories, and both measures increased over the study period. In plots with visible disturbance, mean biomass and carbon stocks declined. Agriculture and fire remained the most frequently recorded drivers of forest degradation in both inventories. Forest management in Liwale District should prioritise limiting agricultural expansion into miombo woodlands and reducing the occurrence of damaging fires. Continued remeasurement of permanent sample plots, using consistent criteria to record disturbance, will help identify where woodland growth and carbon accumulation are sustained and where management intervention is needed. The carbon stock estimates provide a local reference for district carbon accounting and for assessing the feasibility of forest carbon projects.

